# Improvements in *Drosophila melanogaster* embryo cryopreservation methods for long-term storage and recovery

**DOI:** 10.64898/2026.12.21.775842

**Authors:** Amanda L. Neisch, Lavender Hannan, Himanshi Saini, Cooper Gray, Kenrick Sengmany, Kieran Smith, Unitas Y. Vang, John C. Bischof, Thomas S. Hays

## Abstract

*Drosophila melanogaster* is a widely used model organism for biomedical research. Tens of thousands of genetically distinct strains require continuous maintenance as living stocks. Embryo vitrification offers a viable long-term alternative, yet strain-dependent differences in embryo permeability, solvent toxicity during permeabilization, and variable post-warming recovery have limited routine adoption. Here, we describe a systematic optimization of the cryopreservation workflow that improves survival, reproducibility, and practical implementation.

Using two strains, M2 and Oregon-R (OR-A), with markedly different permeabilities, we developed a permeabilization procedure using a stable mixture of heptane and 0.4% 1-butanol that reduced cytotoxicity relative to prior atmosphere-reactive reagents, improved recovery of the poorly permeabilized OR-A strain and was well tolerated by M2 embryos. Extending CPA loading significantly increased OR-A embryo survival without compromising M2 recovery. Engineering improvements in vitrification and rewarming further enhanced post-cryopreservation survival. In the dehydration solution, lowering ethylene glycol from 39% to 32% in 9% sorbitol significantly improved adult survival. To maximize cooling rates via vertical plunging, we engineered a rigid 2 cm × 2 cm frame, 3D-printed directly onto a large-format nylon cryomesh. Warming embryos in 42°C sucrose produced additional gains in post-cryopreservation recovery. Collectively, these optimizations significantly increased embryo-to-adult survival relative to the previous protocol.

The optimized workflow incorporates standardized Stage 16 embryo collections, improves cryogenic storage, and implements resources that facilitate adoption by laboratories and stock centers. These advances provide a practical, reproducible, and scalable platform for routine *Drosophila* cryopreservation, and a foundation for future automation and repository-scale cryo-archiving of valuable genetic resources.

## Introduction

*Drosophila melanogaster* is one of the most extensively used model organisms in biomedical research, providing powerful genetic tools for investigating development, cell biology, neuroscience, aging, and human disease. More than half of the human protein-coding genes have *Drosophila* homologs (Ugur et al. 2016; Reiter et al. 2001), and the combination of sophisticated genetic technologies, rapid generation time, and low maintenance costs has established *Drosophila* as a premier experimental system for functional genomics and disease modeling (Wangler et al. 2015; Kanca et al. 2017; Tower 2019; Zirin et al. 2024; Victor Atoki et al. 2025; Giansanti and Piergentili 2025). As a result, tens of thousands of genetically defined laboratory, stock center, and human disease-modeling strains have been generated that collectively represent an invaluable resource for the biomedical research community.

Despite their value, nearly all *Drosophila* strains are maintained as living populations requiring continual propagation. Routine stock maintenance is labor intensive and exposes strains to contamination, accidental loss, spontaneous mutation, and progressive genetic drift. These risks are particularly important for genetically defined reference populations, including the *Drosophila* Genetic Reference Panel (DGRP; Mackay et al. 2012; Mackay and Huang 2018) and the *Drosophila* Synthetic Population Resource (DSPR; King et al. 2012; Long et al. 2014), where subtle changes in genetic background can compromise quantitative genetic analyses and reproducibility. The need for genetically stable archived strains extends beyond mapping populations to standardized reference strains used in systems neuroscience and patient-derived disease models, where reproducibility depends on preserving defined genetic backgrounds over extended periods.

Embryo cryopreservation offers a compelling alternative, preserving strains in a genetically stable state while eliminating the need for continuous propagation (Steponkus et al. 1990). Although successful cryopreservation of *Drosophila* embryos has been reported, routine adoption has remained limited due to technical challenges associated with the complexity and variable outcomes of previous protocols (Table 1; Steponkus et al. 1990; Mazur et al. 1992a; Mazur et al. 1992b; Mazur et al. 1993; Steponkus and Caldwell 1993; Zhan et al. 2021; Zimmerman et al. 2026).

**Table 1.** *Drosophila* embryo cryopreservation milestones.

| **Year** | **Reference** | **Technical advance** | **Milestone** |
|---|---|---|---|
| 1990 | (Steponkus et al. 1990) | First embryo vitrification | First viable recovery after LN2 storage |
| 1992 | (Mazur et al. 1992b) | Optimized stage and CPA | Recovery of fertile adults |
| 1993 | (Mazur et al. 1993) | Cooling/warming optimization | Defined critical parameters |
| 1993 | (Steponkus and Caldwell 1993) | Optimized protocol | Improved reproducibility |
| 1993 | (Cole et al. 1993) | Detailed protocol | Protocol dissemination |
| 1997 | (Houle et al. 1997) | Mutation assessment | Genetic safety |
| 2021 | (Zhan et al. 2021) | Cryomesh workflow | Broad genotype validation |
| 2021 | (Asaoka et al. 2021) | PGC cryopreservation | Alternative preservation strategy |
| 2022 | (DeBardlabon et al. 2022) | Manual staging | Higher survival |
| 2022 | (Zhan et al. 2022) | Rapid Joule warming | Lower CPA exposure |
| 2024 | (Guo et al. 2024) | Conductive cryomesh | Higher hatch rate |
| 2026 | (Zimmerman et al. 2026) | Fenchone permeabilization | Improved reproducibility |

*Summary: 1990-1993, proof-of-principle and mechanistic optimization; 1993-2020, limited adoption; 2021, first broad multi-strain validation (25 strains); 2022-present, optimization of warming, staging, cooling, and permeabilization.*

Our laboratory recently established a vitrification-based protocol capable of recovering cryopreserved *Drosophila* embryos across multiple laboratory strains (Zhan et al. 2021). While this represented an important proof of principle, broader implementation revealed several remaining barriers to routine use, including strain-dependent permeabilization, CPA toxicity, handling and storage infrastructure, and the need for standardized training resources. Addressing these challenges is essential if cryopreservation is to become a practical technology for preserving genetically defined *Drosophila* resources.

Here, we describe a series of engineering and methodological advances that substantially improve the reliability and applicability of *Drosophila* embryo cryopreservation. Using two strains with markedly different permeabilities, we developed a permeabilization strategy that accommodates diverse genetic backgrounds without increasing toxicity to readily permeabilized strains. We further improved vitrification by reducing cryoprotectant concentration while increasing cooling and warming rates, developed practical tools for long-term cryogenic storage, and created standardized online training resources to facilitate protocol dissemination. Collectively, these advances transform embryo cryopreservation from a specialized laboratory procedure into a broadly applicable strategy for preserving *Drosophila* genetic resources, laying the technological foundation for future automated, repository-scale cryo-archiving of *Drosophila* and other insect genetic resources.

## Materials and Methods

### 1. Experimental Design

The objective of this study was to systematically optimize each major step of the *Drosophila melanogaster* embryo cryopreservation workflow to improve post-cryopreservation survival, reproducibility, and applicability across genetically diverse strains. Individual protocol components, including embryo developmental stage, embryo drying, permeabilization, loading of cryoprotective agents (CPAs), dehydration, vitrification, warming, and post-thaw recovery, were optimized independently while maintaining all remaining cryopreservation procedures constant. Cryopreservation success was quantified as embryo-to-larvae, larvae-to-adult, and overall embryo-to-adult survival.

Additional troubleshooting guidance, solution compositions, and supporting technical information are provided in the Supplementary Information. A detailed Standard Cryopreservation Procedure describing embryo collection, vitrification, warming, and larval recovery is provided as Supplementary Protocol S1. Preparation of all reagents and media is described in Supplementary Protocol S2, and fabrication of custom cryopreservation equipment is described in Supplementary Protocol S3. A summary of the complete optimized workflow and associated critical control points is provided in Supplementary Table S4.

### 2. Experimental Validation of Individual Protocol Components

#### 2.1 Embryo Developmental Stage

To determine the optimal developmental stage for embryo cryopreservation, M2 (Zhan et al. 2021) and Oregon-R (OR-A; lab derivative of BDSC OR stock) embryos were cryopreserved according to the Standard Cryopreservation Procedure (see Supplement S1), except that embryos were collected at two developmental windows. Following 1 h egg collections, embryos were incubated at 20°C for 21h (embryo age ranges from 21-22 h old). For comparison, 1h egg collections were incubated at 20°C for 22h following egg laying and then cryopreserved (embryo age ranges from 22-23 h old; Zhan et al. 2021). Unless otherwise indicated, embryos from each strain were processed using the strain-specific CPA loading period (25 min for M2 and 35 min for OR-A), followed by dehydration, vitrification, warming, and recovery steps.

Post-cryopreservation survival was evaluated by quantifying embryo-to-larvae, larvae-to-adult, and overall embryo-to-adult survival. Six independent biological replicates were performed for the M2 strain and the OR-A strain. These experiments established Stage 16 embryos as the standard developmental stage used throughout all subsequent optimization studies.

The numbers of embryos analyzed in each biological replicate were:

M2 (21–22 h), 25 min swell: 280, 283, 274, 365, 340, 278
M2 (22–23 h), 25 min swell: 614, 625, 367, 347, 405, 340
OR-A (21–22 h), 35 min swell: 316, 788, 586, 301, 656, 421
OR-A (22–23 h), 35 min swell: 769, 796, 674, 794, 814, 748

##### Critical Considerations

Embryos were collected over 1-hour time windows with the first hour of collection discarded in order to minimize developmental heterogeneity. Embryos are incubated at 20°C until Stage 16 is reached.

#### 2.2 Embryo Drying Following Isopropanol Treatment

To determine whether complete removal of residual isopropanol influenced embryo viability and subsequent cryopreservation performance, M2 embryos were processed according to the Standard Cryopreservation Procedure, except that embryos were subjected to one of two drying procedures immediately following immersion in 99.5% isopropanol for 10 s. In the first treatment, embryos were gently blotted to remove excess isopropanol and processed immediately. In the second treatment, embryos were gently blotted and subsequently dried by blowing a gentle stream of humid air across the nylon mesh basket. Once all the residual isopropanol evaporates, the nylon mesh becomes visibly transparent. The complete drying procedure described above was used for all subsequent cryopreservation experiments. To isolate the effect of the drying procedure from subsequent cryopreservation, embryos from both treatment groups were transferred directly into Schneider’s Drosophila medium following permeabilization and cultured overnight at 25°C. Embryo viability was quantified as embryo-to-larvae survival.

Four independent biological replicates were performed. The numbers of embryos analyzed in each replicate were:

Blot only: 311, 211, 338, 464
Blot + complete drying: 269, 452, 467, 513

##### Critical Considerations

Drying must continue only until the nylon mesh basket becomes visibly transparent, signaling complete alcohol evaporation. Pay close attention, over-drying compromises post-permeabilization survival.

#### 2.3 Rhodamine B Membrane Permeability Assay

To compare embryo membrane permeability following alternative permeabilization treatments, 22-23 hr M2 embryos were processed according to the Standard Cryopreservation Procedure, except that embryos were permeabilized using one of three treatments:

1. 100% HPLC-grade n-heptane for 10 s
2. 20% (v/v) D-limonene in HPLC-grade n-heptane for 10 s followed by a 5 s rinse in 100% heptane
3. 0.4% (v/v) 1-butanol in HPLC-grade n-heptane for 120 s followed by a 5 s rinse in 100% heptane.

Following permeabilization and drying, embryos were transferred into the standard CPA loading solution consisting of 13% (w/w) ethylene glycol (EG) in cryobuffer supplemented with 10 mM Rhodamine B (Sigma-Aldrich, R6626) and incubated for 25 min at room temperature. After CPA loading, embryos were rinsed briefly in fresh 13% EG loading solution to remove residual extracellular dye before imaging.

Images of the embryos were acquired immediately after rinsing using a Nikon SMZ1270 stereo microscope equipped with a Nikon Digital Sight 10 camera. Identical magnification and exposure settings were maintained across all treatment groups to allow direct comparison of intracellular Rhodamine B uptake. Intracellular Rhodamine staining was used as a qualitative indicator of successful membrane permeabilization and cryoprotectant accessibility.

##### Critical Considerations

Rhodamine B staining provides a qualitative indicator of membrane permeability and cryoprotectant uptake rather than an absolute measure of intracellular CPA concentration. To prevent lighting and imaging artifacts, compare Rhodamine staining for embryos processed within the same experimental run.

#### 2.4 Survival Following Permeabilization with Alternative Permeabilization Reagents

To determine whether improved embryo permeabilization enhanced post-cryopreservation survival, 22-h-old M2 embryos were cryopreserved according to the Standard Cryopreservation Procedure, except that embryos were permeabilized using one of three alternative permeabilization treatments. Embryos were immersed in:

1. 100% HPLC-grade n-heptane for 10 s
2. 20% (v/v) D-limonene in HPLC-grade n-heptane for 10 s followed by a 5 s rinse in 100% heptane
3. 0.4% (v/v) 1-butanol in HPLC-grade n-heptane for 120 s followed by a 5 s rinse in 100% heptane.

Following permeabilization, embryos were dried by gently blowing by mouth a stream of humid air across the nylon mesh until the basket became transparent. Embryos were subsequently transferred into the cryobuffer. All remaining steps of the cryopreservation procedure, including CPA loading, dehydration, vitrification, warming, CPA unloading, and recovery, were performed according to the Standard Cryopreservation Procedure.

Survival (embryo-to-larvae, larvae-to-adult, embryo-to-adult) was quantified across six independent biological replicates per treatment. Numbers of embryos analyzed in each replicate were:

1. 100% HPLC-grade n-heptane: 238, 186, 181, 129, 147, 186
2. 20% D-limonene: 237, 218, 188, 177, 277, 234
3. 0.4% 1-butanol: 134, 310, 192, 309, 319, 305

##### Critical Considerations

The permeabilization solution (0.4% 1-butanol in heptane) is routinely freshly prepared, however is stable for several months as a mixed solution.

#### 2.5 Stability of D-Limonene Permeabilization Solutions

To determine whether prolonged storage influenced the effectiveness of D-limonene as a permeabilization reagent, 22-h-old M2 embryos were cryopreserved according to the Standard Cryopreservation Procedure, except that embryos were permeabilized using either freshly prepared (1-week-old) or stored (10-week-old; room temperature) permeabilization solution consisting of 20% (v/v) D-limonene (Sigma-Aldrich, 183164) in HPLC-grade n-heptane.

Following permeabilization, embryos were processed according to the Standard Cryopreservation Procedure. Survival (embryo-to-larvae, larvae-to-adult, embryo-to-adult) was quantified across three independent biological replicates per treatment group.

##### Critical Considerations

D-limonene solutions degrade via oxidation during storage, causing significant losses in post-cryopreservation survival over time. Freshly prepared 0.4% 1-butanol in n-heptane avoids the D-limonene instability and should be used exclusively.

#### 2.6. CPA Loading

To determine the optimal CPA loading period, 22-23 h collections of M2 and OR-A embryos were cryopreserved according to the Standard Cryopreservation Procedure, except that embryos were equilibrated in the 13% (w/w) EG loading solution for either 25 min or 35 min before transfer to the 32% (w/w) EG + 9% (w/w) sorbitol dehydration solution. Immediately before transfer into the CPA loading solution, embryos were gently dispersed into a uniform monolayer while submerged in cryobuffer using a fine paintbrush. The underside of the nylon mesh basket was then gently blotted with a Kimwipe® to remove residual cryobuffer and minimize dilution of the loading solution. During CPA loading, embryos were examined periodically under a stereomicroscope to monitor the characteristic osmotic response associated with CPA equilibration. Successful loading was indicated by an initial decrease in embryo volume over the first 3 minutes of CPA exposure followed by gradual swelling to the original volume as intracellular CPA equilibration occurred. If most embryos had not recovered their original morphology after 25 min, loading was continued for an additional 10 min before dehydration.

Survival (embryo-to-larvae, larvae-to-adult, embryo-to-adult) was quantified across six (M2) and (OR-A) independent biological replicates. The M2 25 min swell and OR-A 35 min swell data sets were used also for the 21-22h and 22-23h data comparison.

The numbers of embryos analyzed in each biological replicate were:

M2 (25 min): 614, 625, 367, 347, 405, 340
M2 (35 min): 680, 264, 636, 164, 189, 322
OR-A (25 min): 635, 647, 358, 629, 445, 520
OR-A (35 min): 769, 796, 674, 794, 814, 748

##### Critical Considerations

Dispersing embryos into a uniform monolayer and wicking residual buffer from the mesh bottom prevents loading solution dilution and provides more uniform CPA uptake. The osmotic shrink-swell response serves as a visual and non-destructive method to confirm adequate intracellular CPA equilibration before dehydration.

#### 2.7. Dehydration Conditions and Warming Temperature

To determine the dehydration conditions and warming procedure that maximized post-cryopreservation survival, 22-h-old M2 embryos were cryopreserved according to the Standard Cryopreservation Procedure, except that embryos were permeabilized with heptane alone, and were dehydrated using one of two dehydration solutions and subsequently rewarmed using one of two warming conditions.

Following equilibration in the 13% EG loading solution, embryos were transferred to either:

1. 39% (w/w) EG containing 9% (w/w) sorbitol prepared in cryobuffer
2. 32% (w/w) EG containing 9% (w/w) sorbitol prepared in cryobuffer

Embryos remained in the dehydration solution on ice for 9 min before vitrification on nylon cryomeshes by direct vertical immersion into liquid nitrogen. Following vitrification, embryos were rewarmed by immediate immersion of the cryomesh into 30% (w/w) sucrose prepared in cryobuffer that had been equilibrated either to room temperature or 42°C in a water bath. Following rewarming, embryos from all treatment groups were transferred sequentially into 15% sucrose for 3 minutes and subsequently into two fresh changes of cryobuffer for 10 minutes each. Embryos are transferred to 35mm Petri dishes containing 1mL of Schneider’s Drosophila medium for recovery according to the Standard Cryopreservation Procedure.

Survival (embryo-to-larvae, larvae-to-adult, embryo-to-adult) was quantified across five independent biological replicates per treatment.

The numbers of embryos analyzed in each biological replicate were:

39% EG / Room-temperature sucrose: 307, 312, 517, 386, 454
32% EG / Room-temperature sucrose: 344, 278, 683, 671, 391
39% EG / 42°C sucrose: 808, 625, 509, 253, 400
32% EG / 42°C sucrose: 311, 305, 414, 417, 500

##### Critical Considerations

Blotting the reverse side of the cryomesh with a Kimwipe® to remove excess dehydration solution before vertical plunging maximizes cooling rate. Rapid transfer from liquid nitrogen into 42 °C sucrose improves survival over room temperature sucrose.

### 3. Statistical Analysis

Embryo survival was quantified at three developmental transitions: embryo-to-larvae survival, larvae-to-adult survival, and overall embryo-to-adult survival. For each optimization experiment, independent biological replicates were performed using separately collected embryo cohorts, and the numbers of embryos analyzed in each replicate are reported within the corresponding Methods subsection.

Unless otherwise indicated, optimization experiments were designed so that only a single experimental variable was modified while all remaining cryopreservation procedures were performed according to the Standard Cryopreservation Procedure.

Survival data were analyzed using GraphPad Prism (version 11.0.2; GraphPad Software, San Diego, CA, USA). Statistical analyses were selected according to the experimental design and are identified in the corresponding figure legends. Comparisons involving two experimental groups were analyzed using unpaired two-tailed Student’s t-tests, as appropriate. Experiments involving multiple treatment groups were analyzed using one-way analysis of variance (ANOVA) followed by appropriate post hoc multiple-comparison tests where indicated.

Data are presented as floating bar charts showing the min and max, with the line at the mean, with individual biological replicates shown as data points, unless otherwise indicated. Differences were considered statistically significant at P < 0.05.

#### Critical Considerations

All experiments were performed using independent biological cohorts with a single variable modified at a time. This ensures observed survival differences are directly attributable to the specific parameter tested.

## AI contribution to manuscript preparation

A complete manuscript was drafted by Amanda Neisch (first author) and subsequently revised by Tom Hays (senior author) in collaborative interaction with Claude.ai to improve the flow and wordsmithing of text. AI revisions were further used to extract and reorganize details of the cryopreservation protocol into separate supplemental documents, including the Working Protocol in Supplement 1. This was helpful in providing documents that will facilitate implementation of cryopreservation by interested investigators. AI was not utilized in the visualization of data or the generation of figures.

## Results and Discussion

### Optimizing embryo collection and developmental staging

Stage 16 embryos were previously shown to yield the highest survival after cryopreservation and thus represent the most favorable developmental window for this procedure (Zhan et al. 2021; DeBardlabon et al. 2022). At this stage, morphogenesis is largely complete and the major organ systems have formed, but cuticle has not yet been deposited. This advanced developmental state may confer greater resilience than earlier stages, although the underlying mechanisms remain incompletely understood. We therefore optimized embryo collection and incubation to generate synchronized populations of Stage 16 embryos within a workflow suitable for routine laboratory use.

Because females may retain fertilized eggs, thereby introducing older embryos into the initial collection, the first hour collection was routinely discarded (Zhan et al. 2021). Embryos were collected during narrow 1-h egg-laying windows after pre-clearing females of retained eggs (Figures 1 and 2A). Subsequent collections contained more uniformly aged, newly laid embryos, which were incubated at 20°C until the population reached developmental Stage 16.

**Figure 1.**
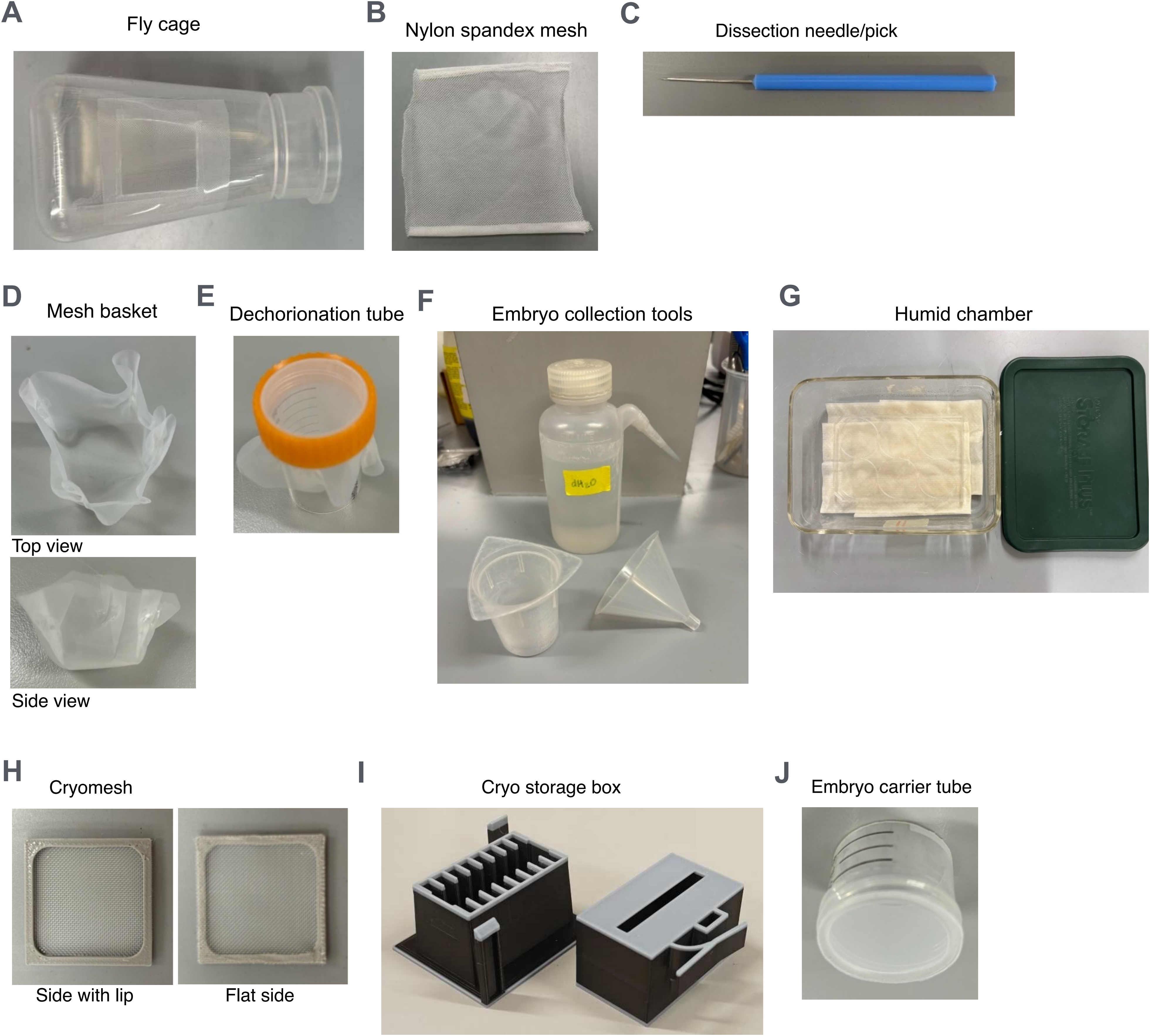
Custom tools developed to support standardized collection, cryopreservation, long-term storage, and recovery of *Drosophila melanogaster* embryos. **(A)** Fly collection cage constructed from a modified 6-ounce *Drosophila* bottle fitted with a side window covered by 255-µm nylon mesh to provide ventilation while supporting synchronized embryo collections. **(B)** Nylon spandex mesh to be stretched across the mouth of the collection cage, permitting females to oviposit onto grape juice agar plates while preventing adult flies from escaping. **(C)** Fine dissection needle (pick) used for manipulation and transfer of larvae during post-thaw recovery. **(D)** Embryo mesh basket fabricated from 110-µm nylon mesh and cyanoacrylate (superglue) adhesive for dechorionation, solvent treatments, and transfer of embryos between solutions throughout the cryopreservation procedure. **(E)** Dechorionation tube constructed from a modified 50-mL conical tube and cap to support the mesh basket during embryo dechorionation and washing. **(F)** Embryo collection tools, including a small funnel, collection beaker, and wash bottle, used to transfer embryos from grape juice collection plates into the mesh basket. **(G)** Humid chamber used during cryoprotectant loading to minimize evaporation and maintain stable solution concentrations throughout CPA equilibration. **(H)** Nylon cryomesh consisting of a 255-µm nylon mesh supported within a 3D-printed frame. The raised lip facilitates handling with forceps, whereas the flat surface is used to collect dehydrated embryos immediately before vitrification. **(I)** 3D-printed cryogenic storage box designed to accommodate up to eight cryomeshes from a single genotype for long-term storage in liquid nitrogen or a −150 mechanical freezer. **(J)** Embryo carrier tube fabricated from a modified 50-mL conical tube fitted to 110-µm nylon mesh with cyanoacrylate glue and used to transfer embryos through the sequential sucrose unloading and recovery solutions following warming.

**Figure 2.**
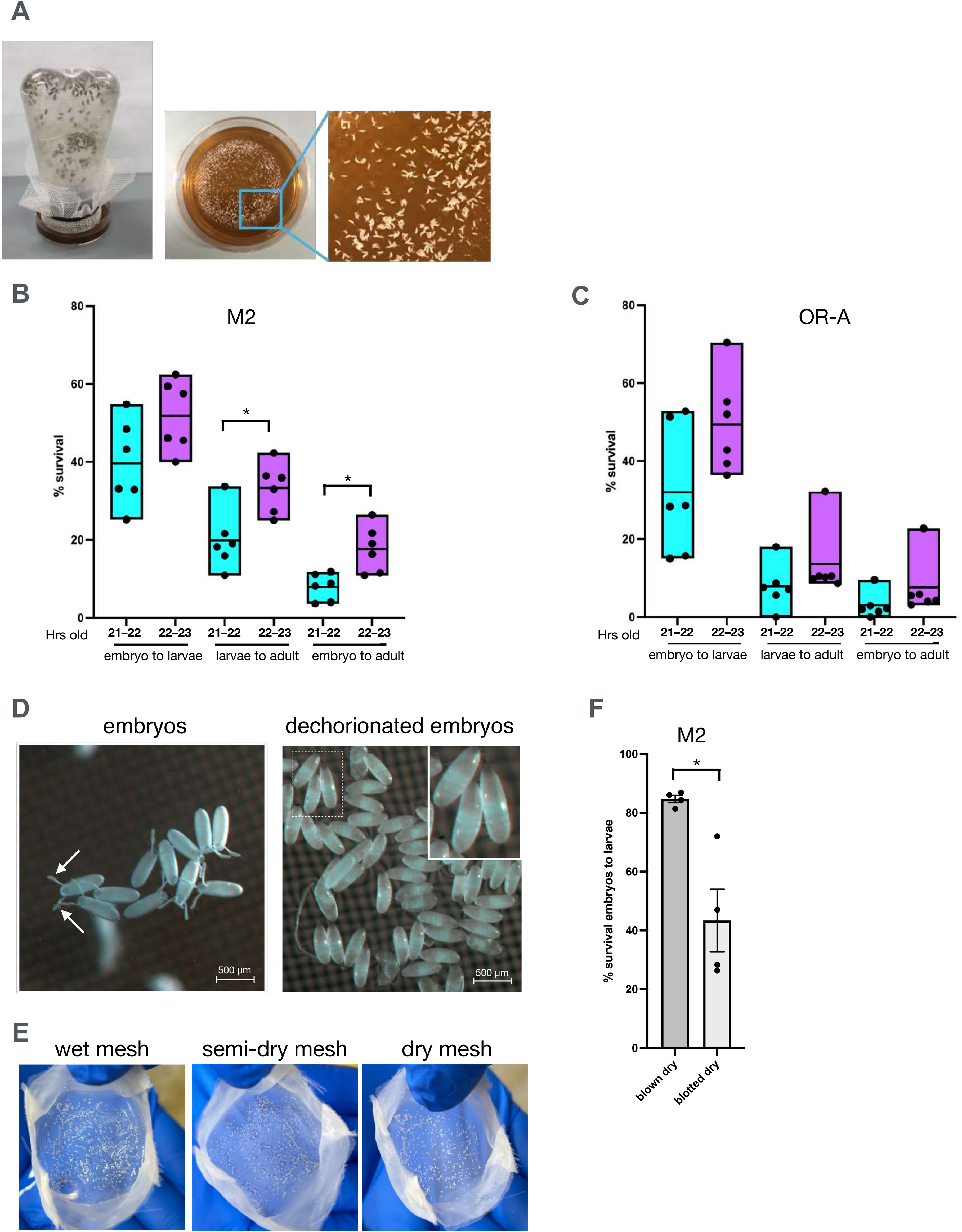
Optimization of embryo developmental stage and post-dechorionation handling before permeabilization. **(A)** Custom embryo collection system used to obtain synchronized embryo populations. Left, fly collection cage; center, embryos collected on grape juice agar plates; right, higher magnification illustrating the uniform distribution of embryos on the collection surface. **(B, C)** Effect of embryo developmental stage on post-cryopreservation embryo-to-larvae, larvae-to-adult, and embryo-to-adult survival of the M2 (B) and Oregon-R (OR-A) (C) strains. Embryos were cryopreserved at either 21–22 h (referred to as 21) or 22–23 h (referred to as 22) after egg laying. The optimized developmental stage (Stage 16; 22–23 h after egg laying under these culture conditions) was adopted for all subsequent experiments. Floating bar graphs show min and max with a line at mean. Unpaired two-tailed t-test results, *P<0.05. **(D)** Embryos before (left) and after dechorionation (right). Intact embryos have visible dorsal appendages shown by white arrows. After dechorionation embryos have visible gut morphology and no longer bear dorsal appendages and are ready for permeabilization. The inset of the boxed region is shown for gut morphology visualization. **(E)** Appearance of the nylon mesh basket during embryo drying following isopropanol treatment. Wet, partially dried, and completely dried mesh surfaces are shown. Complete drying, indicated by the return of the mesh to a transparent appearance, was used as the visual endpoint before heptane/butanol treatment. **(F)** Effect of embryo drying following isopropanol treatment on embryo viability. Embryos that were completely dried using a gentle stream of humid air exhibited significantly higher embryo-to-larvae survival than embryos processed immediately following blotting, demonstrating the importance of complete removal of residual isopropanol before permeabilization. Graph indicates the mean +/- SEM. Unpaired two-tailed t-test result, P<0.05.

In our previous study, embryos incubated at 20°C for approximately 22 hours (after egg laying) exhibited the highest post-cryopreservation survival in the M2 strain (Zhan et al. 2021). To determine whether this developmental window was similarly optimal for genetically distinct strains, we compared cryopreservation survival of embryos aged either 21 (21-22 hrs) or 22 (22-23 hrs) hours in the M2 and OR-A strains. As in our previous study, we observed a trend in better survival for 22h versus 21h embryos for both strains (Figure 2B-C). However, this difference was only statically significant when comparing larval to adult and embryo to adult survial for the M2 strain (Figure 2B).

Following dechorionation and thorough rinsing to remove any remaining bleach solution, embryos were briefly exposed to isopropanol and dried before permeabilization. Complete evaporation of residual isopropanol was readily recognized by the nylon mesh basket becoming visibly transparent (Figure 2E), providing a simple visual indicator that drying was complete. Thorough drying proved to be essential because residual isopropanol carried into the subsequent permeabilization solution significantly reduced embryo survival (Figure 2F), consistent with the known toxicity of residual alcohol during solvent permeabilization (Mazur et al. 1992b).

### Optimizing embryo permeabilization across diverse genetic backgrounds

Following dechorionation, embryos must be permeabilized to permit the exchange of water and CPAs across the vitelline membrane. Because embryo permeability can vary among *Drosophila* strains, permeabilization represents one of the principal determinants of successful cryopreservation (Mazur et al. 1992b). We therefore evaluated alternative permeabilization strategies to improve CPA uptake while minimizing solvent toxicity (Figure 3). Our previous protocol employed HPLC-grade heptane supplemented with 20% D-limonene (Zhan et al. 2021). Although this formulation performed well for several laboratory strains, its effectiveness declined following prolonged storage. D-limonene solutions stored for approximately 10 weeks after preparation produced significantly lower embryo-to-larvae, larvae-to-adult, and embryo-to-adult survival than freshly prepared solutions (Figure 3A). This increase in lethality was consistent with the known oxidation of D-limonene during storage and suggests that reagent stability contributed to variability in cryopreservation outcomes (Karlberg et al. 1992).

**Figure 3.**
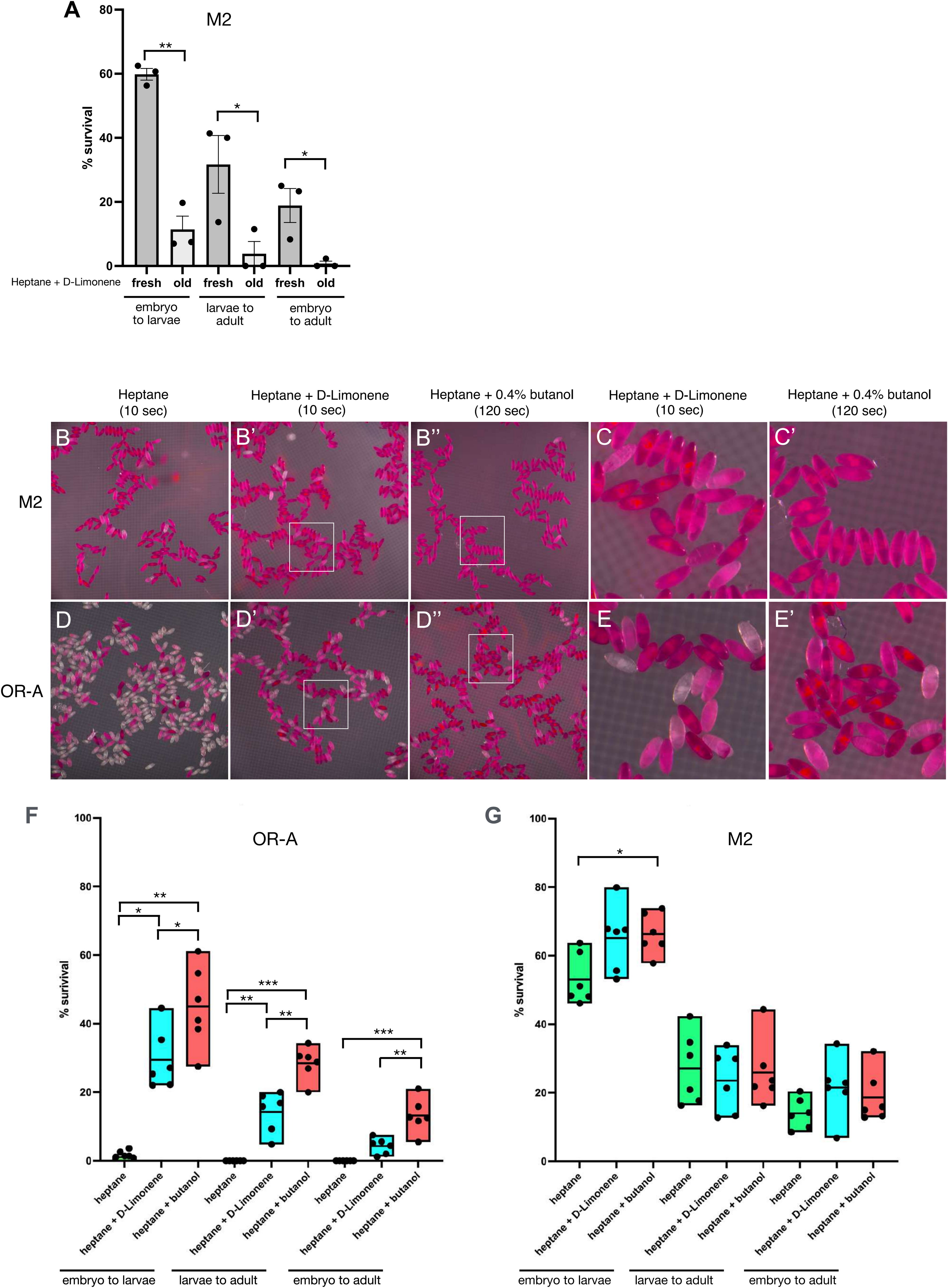
Optimization of embryo permeabilization improves membrane permeability and post-cryopreservation survival. **(A)** Effect of D-limonene storage on embryo survival following cryopreservation. M2 embryos were permeabilized using fresh (1-week-old) or old (10-weeks-old) 20% (v/v) D-limonene in HPLC-grade n-heptane prior to cryopreservation. Prolonged storage substantially reduced embryo-to-larvae, larvae-to-adult, and overall embryo-to-adult survival, indicating toxicity following reagent aging. Graph shows the mean +/- SEM. Unpaired two-tailed t-test results, P<0.05, P<0.001. **(B–E′)** Rhodamine B membrane permeability assay comparing alternative permeabilization treatments of M2 (B–C’) and OR-A (D–E’) following permeabilization in 100% HPLC-grade n-heptane, 20% D-limonene in HPLC-grade n-heptane, and 0.4% (v/v) 1-butanol in HPLC-grade n-heptane. Insets of boxed regions in B’ and B’’ are shown in C and C’, and insets of boxed regions in D’ and D’ are shown in E and E’ respectively. Increased intracellular staining indicates increased membrane permeability and cryoprotectant accessibility. **(F, G)** Effect of permeabilization treatment on post-cryopreservation embryo-to-larvae, larvae-to-adult, and embryo-to-adult survival of OR-A (F) and M2 (G) embryos. Permeabilization with 0.4% 1-butanol in HPLC-grade n-heptane for 2 minutes significantly improved embryo survival compared to heptane alone for 10 s and generally outperformed D-limonene for 10 s, particularly in the OR-A strain. Floating bar graphs indicate min and max with a line at the mean. One way-ANOVA followed by a post hoc Bonferroni’s multiple-comparisons test for each survival metric. P values are indicated in the figure, *P < 0.05; **P < 0.001; ***P < 0.0001.

To examine strain-dependent differences in permeabilization, we compared two genetically distinct strains representing opposite ends of the permeability spectrum. The M2 strain is readily permeabilized using conventional methods, whereas OR-A consistently exhibited reduced permeability and lower cryopreservation survival. 10 mM Rhodamine B dissolved in the 13% EG solution was used as a qualitative indicator of membrane permeability and CPA uptake following permeabilization (Rand et al. 2010; Rand 2014). M2 embryos accumulated Rhodamine B following treatment with either heptane alone or heptane containing D-limonene, indicating efficient CPA entry (Figure 3B,C). In contrast, OR-A embryos exhibited little dye uptake following treatment with heptane alone and only partial, highly variable uptake after permeabilization with heptane plus D-limonene (Figure 3D,E). Considerable variation in Rhodamine B uptake was observed among embryos within the same preparation, indicating inconsistent permeabilization and heterogeneous CPA loading.

Evaluating alternative solvents revealed that 1-butanol treatment produced substantially more uniform Rhodamine B uptake in OR-A embryos while maintaining efficient CPA loading in the M2 strain (Figure 3B-E). Rhodamine B staining was both stronger and more homogeneous than that observed following D-limonene treatment, indicating more consistent membrane permeabilization across the embryo population. The functional significance of these differences was evaluated by comparing post-cryopreservation survival following permeabilization with heptane alone, heptane plus 20% D-limonene, or heptane plus 0.4% 1-butanol. In the M2 strain, embryo-to-larvae survival was significantly improved by 1-butanol relative to heptane alone, whereas larvae-to-adult and overall embryo-to-adult survival were similar among the three treatments (Figure 3G). In contrast, the permeabilization method had a pronounced effect on survival of the OR-A strain (Figure 3F). Heptane alone resulted in very poor embryo-to-larvae survival, and no adults were recovered. Addition of D-limonene improved survival relative to heptane alone but produced only limited adult recovery. Permeabilization with 0.4% 1-butanol in heptane significantly increased embryo-to-larvae, larvae-to-adult, and overall embryo-to-adult survival compared with both previous treatments, demonstrating that improved membrane permeabilization substantially enhances recovery of strains that are otherwise difficult to cryopreserve.

The butanol treatment avoided the lethality associated with exposure to oxidized D-limonene solutions (Karlberg et al. 1992) and improved permeabilization and recovery of the poorly permeabilized OR-A strain. The butanol treatment showed no additional toxicity and lethality in more readily permeabilized M2 embryos.

### Optimizing CPA loading through morphological assessment of embryo permeability

Following permeabilization, embryos must be loaded with sufficient concentrations of intracellular CPA to support vitrification while minimizing osmotic and chemical stress. We therefore optimized CPA loading conditions and evaluated whether morphological changes during loading could serve as a practical indicator of successful CPA equilibration (Figure 4).

**Figure 4.**
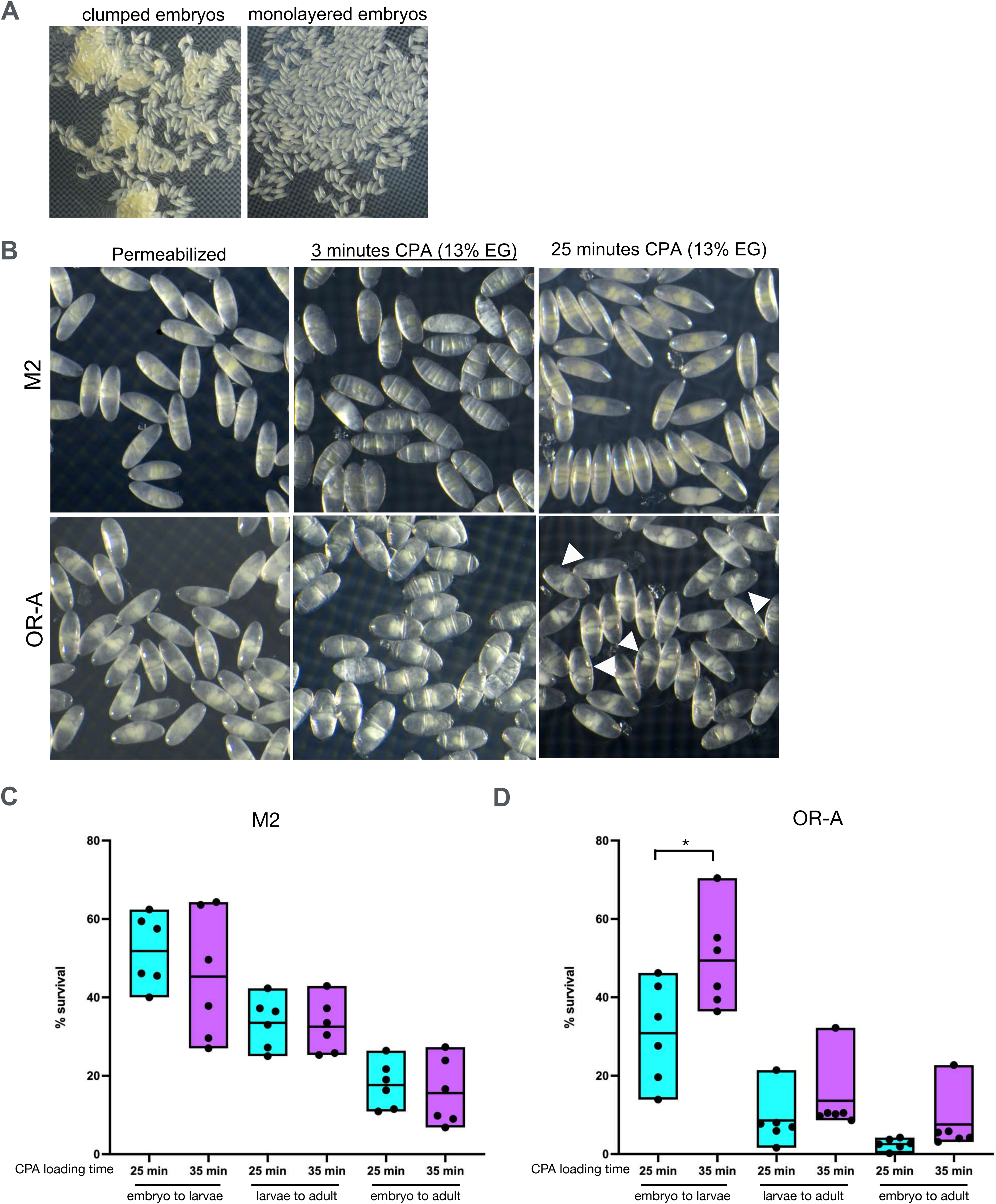
Optimization of cryoprotectant agent (CPA) loading improves intracellular cryoprotectant equilibration and post-cryopreservation survival. **(A)** Embryos frequently clumped together following permeabilization (left) and were gently dispersed into a uniform monolayer before transfer into the CPA loading solution (right). Monolayering ensured individual embryos were evenly exposed to the loading solution and prevented localized differences in CPA equilibration. **(B)** Initial shrinkage and surface striations reflect osmotic water loss after transfer into the hyperosmotic solution, and progressive morphological recovery during incubation indicates intracellular CPA equilibration. Representative OR-A embryos (arrows) exhibit less complete swelling after 25 min, suggesting slower CPA equilibration than observed in the M2 strain. **(C, D)** Effect of CPA loading time on post-cryopreservation survival of M2 (C) and OR-A (D) embryos. Embryos were loaded in the 13% ethylene glycol solution for either 25 min or 35 min before dehydration and vitrification. Increasing the loading period significantly improved embryo-to-larvae survival in the OR-A strain, whereas no significant improvement was observed for the M2 strain, indicating strain-specific differences in CPA equilibration kinetics. Floating bar graphs show min and max with a line at mean. Unpaired two-tailed t-test results, *P<0.05.

Monolayer exposure to the loading solution induced a characteristic osmotic shrink–swell response (Figure 4B). Within three minutes, permeabilized embryos exhibited surface striations from hypertonic water loss before gradually regaining volume as EG entered the embryo and osmotic equilibrium was restored. This characteristic sequence provided a rapid, non-destructive visual indicator that intracellular CPA loading was progressing normally.

The shrink-swell response also revealed strain-dependent differences in CPA equilibration. Most M2 embryos completed the loading process within approximately 25 min, whereas OR-A embryos frequently required an additional 10 min before recovering their original morphology. To determine whether these observations correlated with cryopreservation success, embryos from both strains were cryopreserved following either 25 or 35 min of CPA loading.

Extending CPA loading from 25 to 35 min did not significantly alter embryo-to-larvae, larvae-to-adult, or overall embryo-to-adult survival in the M2 strain (Figure 4C, 17.6% vs 15.6% embryo-to-adult). In contrast, OR-A embryos exhibited significantly improved embryo-to-larvae survival following 35 min of CPA loading, together with a corresponding positive trend in adult recovery (Figure 4D, 2.5% vs 7.6% embryo-to-adult). Throughout protocol optimization, embryos that failed to exhibit the characteristic shrink-swell response generally produced poor post-cryopreservation survival, suggesting incomplete CPA loading or inadequate permeabilization. The shrink-swell response is a key signifier of strain-to-strain differences after permeabilization; embryos can be loaded for 25 min when swelling is complete, or extended (e.g., 35 mins) if swelling is incomplete.

### Engineering improvements reduce CPA toxicity and enhance vitrification, warming, cryogenic storage, and embryo recovery

Following optimization of embryo permeabilization and CPA loading, we next examined whether modifications to dehydration, cooling, warming, storage, and recovery could further improve post-cryopreservation survival (Figure 5). Because successful vitrification depends on balancing adequate dehydration with minimizing CPA toxicity, we evaluated whether improvements in cooling and warming efficiency would permit the use of lower cryoprotectant concentrations without compromising embryo survival. Reducing the EG concentration during dehydration (from 39% to 32%) significantly improved post-cryopreservation adult recovery (Figure 5A). Survival was further enhanced when combined with rapid warming in 42°C sucrose, confirming that optimized thermal transfer permits lower, less toxic cryoprotectant concentrations. Cryomeshes were then plunged vertically into liquid nitrogen, allowing nitrogen vapor bubbles to escape readily during immersion and improving cooling efficiency (Guo et al. 2024). To facilitate long-term cryogenic storage, we developed a compact 3D-printed storage device capable of holding up to eight cryomeshes from a single genotype (Figure 5B). The open architecture maintains cryomeshes surrounded by liquid nitrogen during handling and transfer while remaining compatible with conventional cryogenic storage boxes and liquid nitrogen shipping containers.

**Figure 5.**
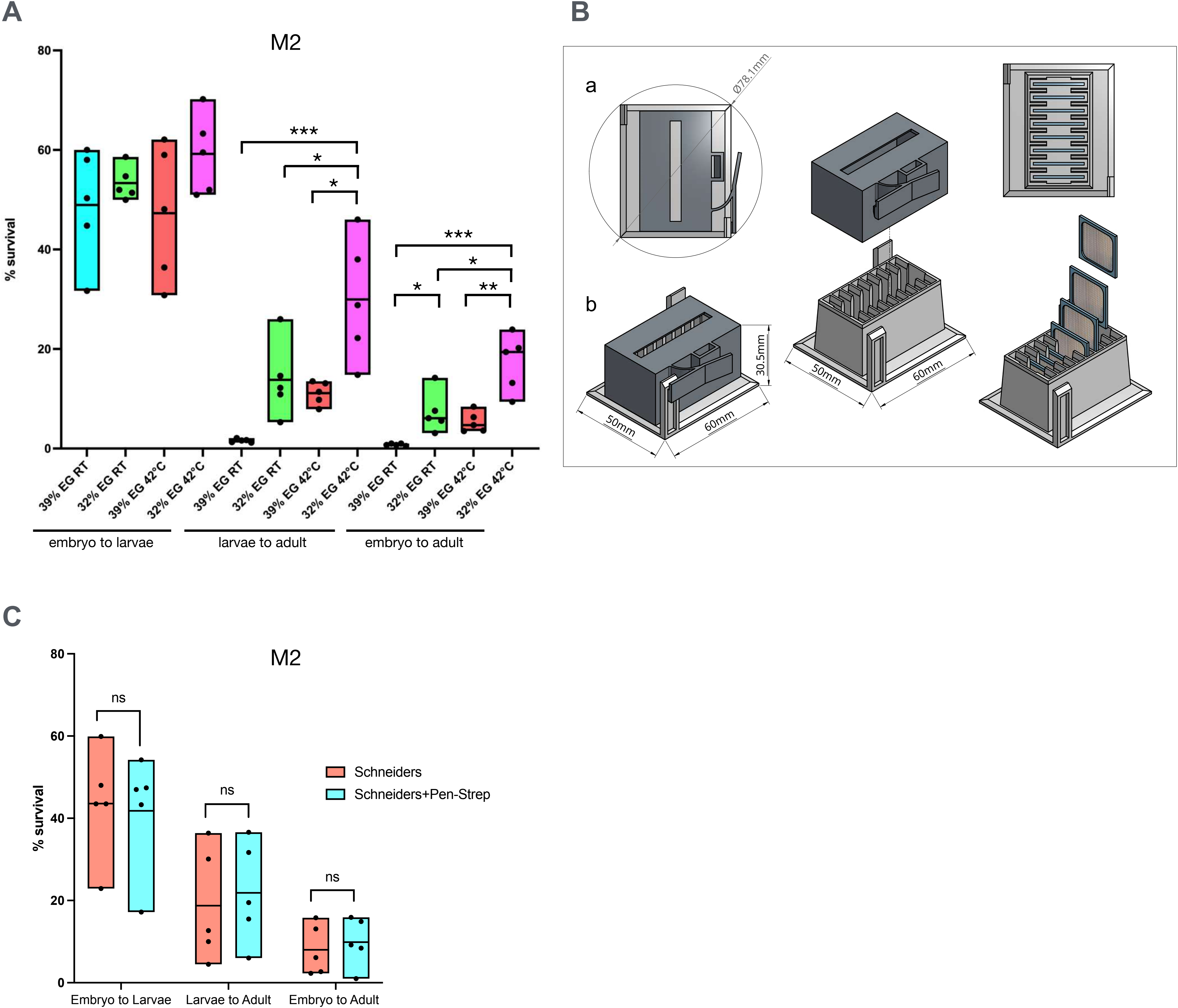
Optimization of dehydration and warming conditions, recovery, and long-term cryogenic storage infrastructure. **(A)** M2 embryos were cryopreserved using dehydration solutions containing either 39% or 32% (w/w) ethylene glycol (EG) + 9% (w/w) sorbitol. Embryos were then rewarmed in 30% (w/w) sucrose in cryobuffer either at room temperature (RT) or at 42°C. Floating bar graphs indicate min and max with a line at the mean. One way-ANOVA followed by a post hoc Tukey’s multiple-comparisons test for each survival metric. P values are indicated in the figure, *P < 0.05, **P<0.001, ***P < 0.0001 **(B)** 3D renderings of the custom cryogenic storage box developed for long-term storage of vitrified embryos. The storage box accommodates up to eight cryomeshes, while maintaining secure cryogenic storage in liquid nitrogen or a −150°C mechanical freezer. Shown are overall dimensions, vented lid design, internal mesh supports and placement of cryomeshes within the storage box. (a) Top view, (b) side view. **(C)** Effect of recovery medium on post-cryopreservation survival. Following warming and cryoprotectant unloading, embryos were recovered overnight in either Schneider’s Drosophila medium alone or Schneider’s medium supplemented with 1× Penicillin–Streptomycin. No significant differences in embryo-to-larvae, larvae-to-adult, or overall embryo-to-adult survival were observed, indicating that routine antibiotic supplementation was not required under the conditions used in this study. Unpaired two-tailed t-test results, ns=not significant.

Following warming and stepwise CPA unloading, embryos were recovered in Schneider’s Drosophila medium. Supplementation of the recovery medium with 1× Penicillin–Streptomycin consistently reduced microbial contamination while having no detectable effect on embryo-to-larvae, larvae-to-adult, or overall embryo-to-adult survival (Figure 5C), improving the robustness of routine embryo recovery.

Collectively, these results are consistent with previous findings showing cryopreservation must be optimized as a coordinated cryobiological system that reflects the combined effects of CPA composition, permeabilization, dehydration, and recovery. Improved thermal transfer permitted reduction of EG in the dehydration solution, decreasing chemical and osmotic injury while improving survival. The accompanying storage hardware extends these biological improvements into a format suitable for routine cryogenic handling. Based on these results, 32% EG with 9% sorbitol, vertical vitrification on nylon cryomeshes, warming in 42°C sucrose, and antibiotic-supplemented recovery medium were incorporated into the optimized workflow.

### Standardizing implementation of an optimized cryopreservation platform

The methodological improvements described above substantially increased the reliability and reproducibility of *Drosophila* embryo cryopreservation. To facilitate broader implementation, we developed standardized training resources and supporting hardware designed to simplify protocol adoption and improve consistency among laboratories (Figure 6). A central component of this effort is an interactive Canvas-based training platform that organizes the cryopreservation procedure into stepwise instructional modules (Figure 6A,B). The platform integrates detailed written protocols, reagent formulations, troubleshooting guides, instructional videos, downloadable CAD files for custom-designed equipment, and links to relevant literature within a single online environment, allowing users to move readily between protocol instructions and supporting technical information while performing individual steps of the procedure.

**Figure 6.**
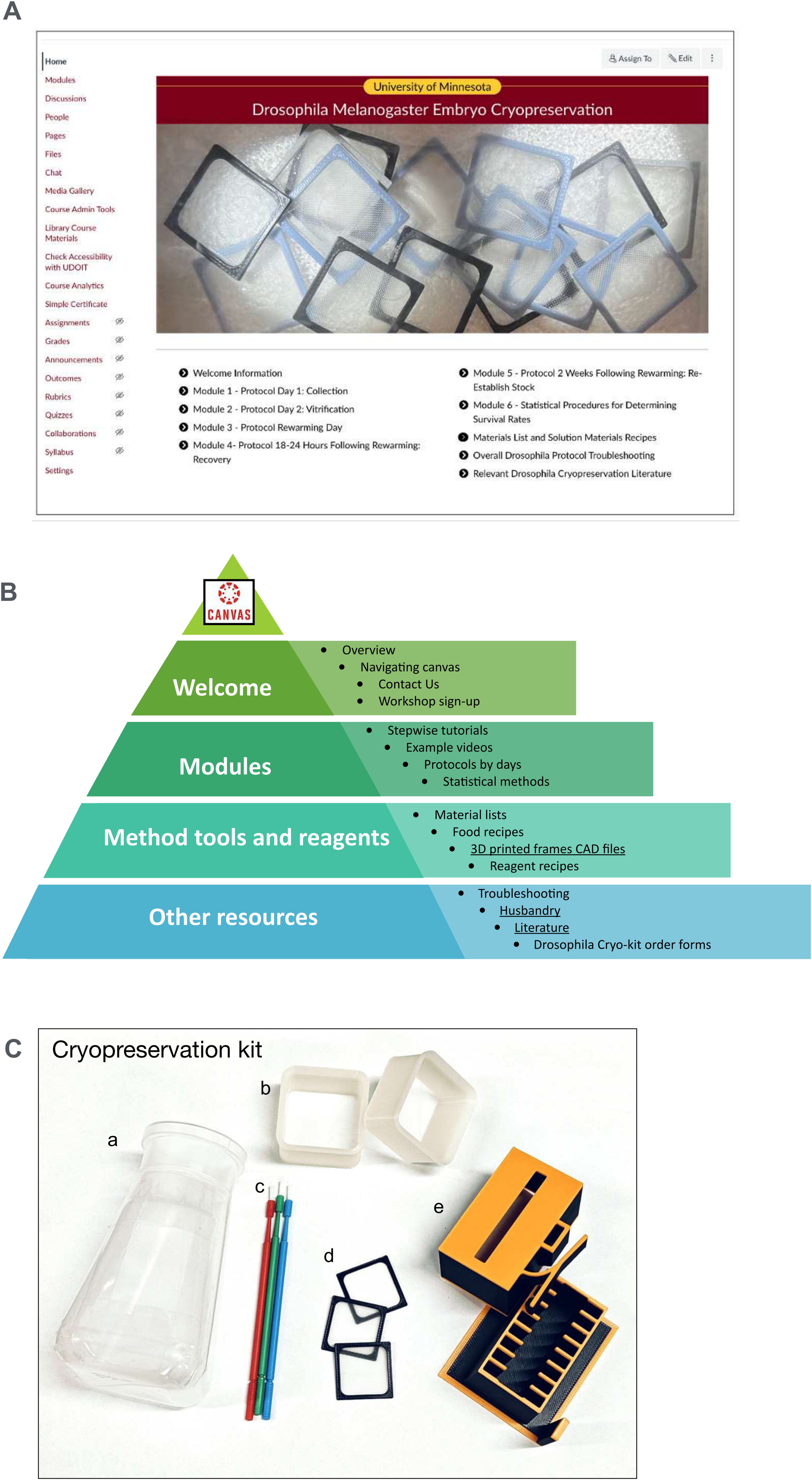
Community resources developed to support dissemination and adoption of the *Drosophila melanogaster* embryo cryopreservation platform. **(A)** Homepage of the online training platform (implemented using Canvas) developed to guide new users through the complete embryo cryopreservation workflow. The website provides introductory information, workshop registration, contact information, protocol navigation, and access to supporting documentation. (For access to Canvas site visit: www.xxxxxxxx; Contact: Kieran Smith at UMN) **(B)** Educational materials are organized into four major components: Welcome; Protocol Modules; Methods, Tools, and Reagents; and Additional Resources. **(C)** Standardized cryopreservation kit distributed during hands-on training workshops. The kit contains the principal reusable tools required for embryo cryopreservation, including **(a)** fly collection cage, **(b)** redesigned square mesh basket for embryo processing and recovery, **(c)** disposable paintbrushes, **(d)** nylon cryomeshes, and **(e)** custom cryogenic storage box.

To further promote standardized implementation, we assembled a *Drosophila* Cryopreservation Kit containing the specialized equipment required for embryo collection, permeabilization, vitrification, cryogenic storage, warming, and recovery (Figure 6C). The kit incorporates the custom-designed embryo baskets, cryomeshes, carrier tubes, storage devices, and related accessories developed during protocol optimization, minimizing laboratory-to-laboratory variation while facilitating adoption by laboratories with limited prior experience in cryobiology.

These implementation resources are integral to the platform, not ancillary add-ons: a technically demanding method cannot be disseminated reproducibly through a written protocol alone. Standardized equipment, visual instruction, and hands-on training reduce operator-dependent variation and lower the barrier to adoption for laboratories with limited cryobiology experience, together providing a unified framework for implementation across laboratory settings.

### Current limitations and future directions

As genomic technologies and disease models grow more sophisticated, preserving genetically authentic *Drosophila* strains will become increasingly important for experimental rigor, reproducibility, and cross-laboratory comparisons. The Bloomington *Drosophila* Stock Center (BDSC) currently safeguards tens of thousands of genetically defined fly strains through continuous propagation, an indispensable resource for investigators worldwide (Zheng 2024). Although the advances described here substantially improve the robustness and applicability of *Drosophila* embryo cryopreservation, opportunities remain for further development. Several steps of the current workflow, including embryo collection, developmental staging, permeabilization, CPA exchange, and recovery, remain labor intensive and are well suited for automation. Integration of machine vision, microfluidics, robotic handling, and automated cryogenic storage technologies offers the potential to transform embryo cryopreservation from a laboratory-scale procedure into a repository-scale cryo-archiving platform capable of supporting the long-term preservation of hundreds of thousands of genetically unique *Drosophila* strains. Such advances would complement existing stock-center operations while enabling permanent preservation of experimentally authenticated genetic resources at an unprecedented scale.

This systematic optimization of the Drosophila embryo cryopreservation workflow addresses key technical hurdles in permeabilization, CPA equilibration, thermal transfer, and embryo recovery. The use of a well-tolerated, broad-spectrum permeabilization reagent, morphology-based monitoring of CPA loading through the shrink–swell response, and standardized cryogenic hardware improves process control and helps reduce the strain-dependent variability and reproducibility challenges that have limited routine adoption. Together, these advances establish a practical foundation for embryo cryopreservation in individual laboratories and stock centers. Broader validation across additional genetic backgrounds and independent laboratories will be important for defining the full range of strain-specific responses and reproducibility across settings. Future automation should incorporate the critical process-control features identified here—including developmental staging, effective permeabilization, shrink–swell monitoring, and rapid thermal transfer—to enable robust, repository-scale archiving of genetic resources.

### Data and Reagent

Strains are available upon request. Cryopreservation tools are available upon request at cost, if not available commercially. The authors affirm that all data necessary for confirming the conclusions of the article are present within the article, figures, and tables.

## Acknowledgements

We thank Tam-Linh Nguyen for assistance with training lab members in the protocol and assistance in organizing the Canvas website. Generative AI was used to improve the flow of the original text and to extract and reorganize details of the cryopreservation protocol into supplemental documents (Claude Opus 5.5).

## Study Funding

This work was supported by an NIH grant R24OD034063 to JCB and TSH.

## References

Asaoka, M., Y. Sakamaki, T. Fukumoto, K. Nishimura, M. Tomaru et al., 2021 Offspring production from cryopreserved primordial germ cells in Drosophila. Commun Biol 4 (1):1159.

Cole, K.W., P.D. Schreuders, A.P. Mahowald, and P. Mazur, 1993 Procedure for the permeabilization and cryobiological preservation of Drosophila embryos. Oak Ridge Natn. Lab. Rep.:29pp.

DeBardlabon, K.M., A. Rajamohan, and J.P. Rinehart, 2022 Vitrification of manually stage-selected embryos of Drosophila have significantly higher survival and emergence - Consequences for insect germplasm storage. Cryobiology 105:83–87.

Giansanti, M.G., and R. Piergentili, 2025 Drosophila: A Versatile Model in Biology and Medicine. Int J Mol Sci 26 (11).

Guo, Z., N. Zuchowicz, J. Bouwmeester, A.S. Joshi, A.L. Neisch et al., 2024 Conduction-Dominated Cryomesh for Organism Vitrification. Adv Sci (Weinh) 11 (3):e2303317.

Houle, D., A.S. Kondrashov, L.Y. Yampolsky, S. Caldwell, and P.L. Steponkus, 1997 The effect of cryopreservation on the lethal mutation rate in Drosophila melanogaster. Genet Res 69 (3):209–213.

Kanca, O., H.J. Bellen, and F. Schnorrer, 2017 Gene Tagging Strategies To Assess Protein Expression, Localization, and Function in Drosophila. Genetics 207 (2):389–412.

Karlberg, A.T., K. Magnusson, and U. Nilsson, 1992 Air oxidation of d-limonene (the citrus solvent) creates potent allergens. Contact Dermatitis 26 (5):332–340.

King, E.G., S.J. Macdonald, and A.D. Long, 2012 Properties and power of the Drosophila Synthetic Population Resource for the routine dissection of complex traits. Genetics 191 (3):935–949.

Long, A.D., S.J. Macdonald, and E.G. King, 2014 Dissecting complex traits using the Drosophila Synthetic Population Resource. Trends Genet 30 (11):488–495.

Mackay, T.F., S. Richards, E.A. Stone, A. Barbadilla, J.F. Ayroles et al., 2012 The Drosophila melanogaster Genetic Reference Panel. Nature 482 (7384):173–178.

Mackay, T.F.C., and W. Huang, 2018 Charting the genotype-phenotype map: lessons from the Drosophila melanogaster Genetic Reference Panel. Wiley Interdiscip Rev Dev Biol 7 (1).

Mazur, P., K.W. Cole, J.W. Hall, P.D. Schreuders, and A.P. Mahowald, 1992a Cryobiological preservation of Drosophila embryos. Science 258 (5090):1932–1935.

Mazur, P., K.W. Cole, and A.P. Mahowald, 1992b Critical factors affecting the permeabilization of Drosophila embryos by alkanes. Cryobiology 29 (2):210–239.

Mazur, P., K.W. Cole, P.D. Schreuders, and A.P. Mahowald, 1993 Contributions of cooling and warming rate and developmental stage to the survival of Drosophila embryos cooled to −205 degrees C. Cryobiology 30 (1):45–73.

Rand, M.D., 2014 A method of permeabilization of Drosophila embryos for assays of small molecule activity. J Vis Exp (89).

Rand, M.D., A.L. Kearney, J. Dao, and T. Clason, 2010 Permeabilization of Drosophila embryos for introduction of small molecules. Insect Biochem Mol Biol 40 (11):792–804.

Reiter, L.T., L. Potocki, S. Chien, M. Gribskov, and E. Bier, 2001 A systematic analysis of human disease-associated gene sequences in Drosophila melanogaster. Genome Res 11 (6):1114–1125.

Steponkus, P.L., and S. Caldwell, 1993 An optimized procedure for the cryopreservation of Drosophila melanogaster embryos. Cryo-letters 14:377––382.

Steponkus, P.L., S.P. Myers, D.V. Lynch, L. Gardner, V. Bronshteyn et al., 1990 Cryopreservation of Drosophila melanogaster embryos. Nature 345 (6271):170–172.

Tower, J., 2019 Drosophila Flies in the Face of Aging. J Gerontol A Biol Sci Med Sci 74 (10):1539–1541.

Ugur, B., K. Chen, and H.J. Bellen, 2016 Drosophila tools and assays for the study of human diseases. Dis Model Mech 9 (3):235–244.

Victor Atoki, A., P.M. Aja, T.S. Shinkafi, E.N. Ondari, A.I. Adeniyi et al., 2025 Exploring the versatility of Drosophila melanogaster as a model organism in biomedical research: a comprehensive review. Fly (Austin) 19 (1):2420453.

Wangler, M.F., S. Yamamoto, and H.J. Bellen, 2015 Fruit flies in biomedical research. Genetics 199 (3):639–653.

Zhan, L., Z. Han, Q. Shao, M.L. Etheridge, T. Hays et al., 2022 Rapid joule heating improves vitrification based cryopreservation. Nat Commun 13 (1):6017.

Zhan, L., M.G. Li, T. Hays, and J. Bischof, 2021 Cryopreservation method for Drosophila melanogaster embryos. Nat Commun 12 (1):2412.

Zheng, X., 2024 An Introductory Guide to Using Bloomington Drosophila Stock Center and FlyBase for Aging Research. Cells 13 (14).

Zimmerman, D.M., R.H. Yin, M. Vaca, A.D.T. Samuel, and B.L. de Bivort, 2026 Permeabilization with fenchone enhances cryopreservation of Drosophila embryos. Biol Lett 22 (3).

Zirin, J., B. Jusiak, R. Lopes, B. Ewen-Campen, J.A. Bosch et al., 2024 Expanding the Drosophila toolkit for dual control of gene expression. Elife 12.

